# What to curate and report when reusing public biomedical data

**DOI:** 10.64898/2026.12.26.776928

**Authors:** Manal A. Nael, Laxman Alakonda, Khaled M. Elokely

## Abstract

**Objective:** To measure how curation decisions change which public records support a biomedical analysis.

**Materials and Methods:** We compared ClinVar classifications across 45 genes in two releases and tested how zero handling changed completeness in 123 metabolomics studies. We examined eight additional projects separately.

**Results:** Of ClinVar groups with differing classifications, 35.1% appeared uniform after grouping in 2026 and 35.5% in 2025. Accepting text zeros paired with JSON nulls added 2,575 complete rows in Metabolomics Workbench. Withholding recorded zeros removed 2,650 in MetaboLights. In one additional project, exports agreed on every shared value but differed by 205 feature rows.

**Discussion:** Checking file inventories can reveal omissions that comparisons of shared records miss.

**Conclusion:** Before analysis, define which observations can be combined. Report exclusions, retain the original evidence and quantify the effect of an alternative rule.

**OBJECTIVE:** Preparing a dataset from public databases is a scientific act. Researchers decide which observations are comparable and, in doing so, which questions the dataset can answer. As we demonstrated in our previous work, database curation is essential because measurements with the same label can represent different biological events.[1] The choice of measurements defines the scope of a predictive claim.[2]

We asked how often grouping ClinVar classifications conceals differences among submitters and how the treatment of zeros changes which metabolomics records qualify for analysis. We propose a template for reporting these decisions and their consequences.

## BACKGROUND AND SIGNIFICANCE

Consider two assays that report an IC_50_, the concentration that reduces a measured signal by half. One measures displacement of a labeled ligand from a receptor. The other measures inhibition of a cellular response to an agonist. Only the second directly tests whether a compound inhibits receptor signaling.

In our opioid receptor study, we used a pharmacology ontology to distinguish the action attributed to a compound from the signal measured in each assay.[1] The ontology defines the terms and rules we used to interpret assay descriptions. The CURATO-OPIOID archive on Zenodo provides the ontology, curated records and code.[3]

Similar choices arise when researchers reduce several variant classifications to one label or treat every filled cell in a metabolite table as a measurement. Readers need the original submissions and sample links to reconstruct those decisions.

## MATERIALS AND METHODS

### A dataset contract

We adapted the dataset contract we proposed for predictive modeling.[2] This written plan defines the research question, the source release, the unit of observation and the rules for combining records. It specifies how to handle conflicts and missing information and which alternative rule to test. Each decision links to the source value and records the reason for inclusion or exclusion. We compared rules retrospectively. For each comparison, we held the source records fixed and changed one decision. We measured the effect on the number of groups with differing classifications or the number of complete feature rows.

### ClinVar classifications

ClinVar retains individual submissions and aggregate classifications.[4, 5] We used the December 2026 submission and variant summaries for 45 genes selected to span submission volumes and allele matching problems. We repeated the analysis in December 2025 data.[6] Within each exact submitted gene symbol, we kept the latest version of each submission accession for a given Variation ID. We required a named submitter, one labeled condition code, an eligible germline classification and a unique GRCh38 allele. We excluded flagged submissions and entries without a classification.

We grouped submissions by gene, sequence accession, position, reference and alternate alleles, and condition code. We used exact matches for codes beginning with C followed by digits and examined CN codes separately because they can describe broad phenotypes. We required at least two distinct submitter names after normalizing case, spacing and Unicode.

We used a fixed dictionary to map submitted classifications to terms and counted groups with different terms. We then combined pathogenic with likely pathogenic, benign with likely benign, and the levels of uncertain significance with one another. We counted how many groups no longer showed a difference. We also calculated that proportion for each gene, giving each gene equal weight, and repeated the pooled comparison after omitting one gene at a time.

For 2026, we checked reference alleles against the UCSC GRCh38 sequence and left-aligned and trimmed variants with BCFtools.[7, 8] We matched each versioned submission to the ClinVar XML release by Variation ID and accession.[9] We checked that classification terms agreed across formats after ignoring case. We repeated the comparison using organization identifiers and, separately, submissions with one matching XML condition code. In separate analyses we kept only submissions that contributed to the aggregate classification or groups in which all submissions specified the same interpretable mode of inheritance. We compared group membership with a second reading of the source files and checked that the original submissions could be recovered after grouping.

### Metabolomics feature tables

We selected 62 Metabolomics Workbench studies and 61 MetaboLights studies covering varied assays and file layouts.[10, 11] These represented 122 projects. We aligned Workbench text and JavaScript Object Notation (JSON) exports by analysis, feature and sample.[12] We traced MetaboLights columns through sample, assay and metabolite assignment files. A separate calculation checked the original cell values against the counts for each table.

A feature row was complete if it contained an admissible number in every linked sample column, including controls. Rows without linked columns were ineligible. We kept blanks, unknowns, unresolved formats, limits without numbers and conflicting exports separate. We did not impute values.

Our base rule counted numeric zeros unless the exports conflicted. The alternative Workbench rule also counted text zeros paired with JSON nulls. In MetaboLights we tested the effect of withholding recorded zeros. We repeated each comparison with equal weight per eligible project, omitting one project at a time and restricting columns to those classified as study samples. We screened names and metadata for controls and pooled samples. In MetaboLights we also required an explicit experimental sample designation for the restricted comparison. We applied the same rules to eight additional projects selected by catalog metadata before examining their measurement files, four from each repository.

To examine identification ambiguity, we retained original names and identifiers.[13] For fields labeled PUBCHEM that contained separators, we queried compound identifiers in PubChem and compared the returned structure identifiers (InChIKeys).[14, 15] We withheld strings that also fit the pattern of a number with thousands separators.

## RESULTS

### How grouping changes the visibility of disagreement

For MYH7 Variation ID 43088 and condition C0007193, one submission reported “pathogenic” and another “likely pathogenic.” After grouping, both carried the same label.[6, 9] Of 47,691 eligible groups in 2026, 18,411 contained different terms. Combining related terms concealed 6,466 of these differences (35.1%, Table 1).

**Table 1.**
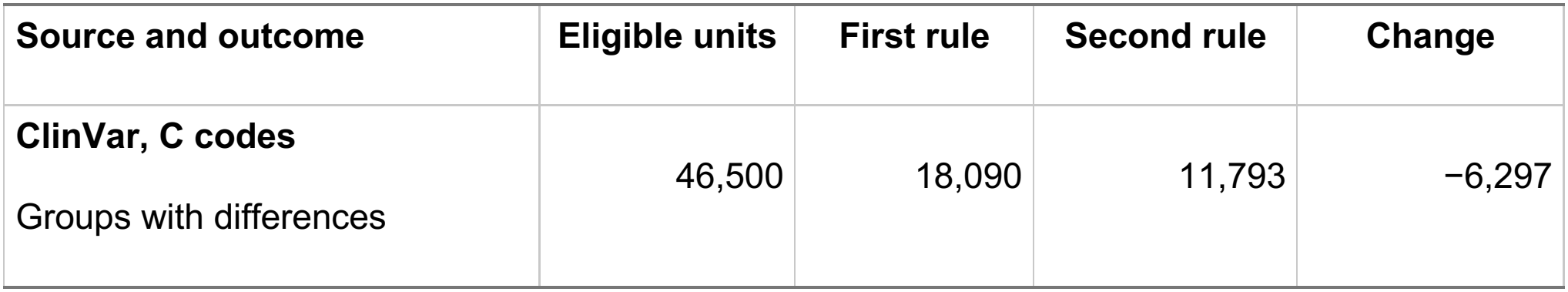
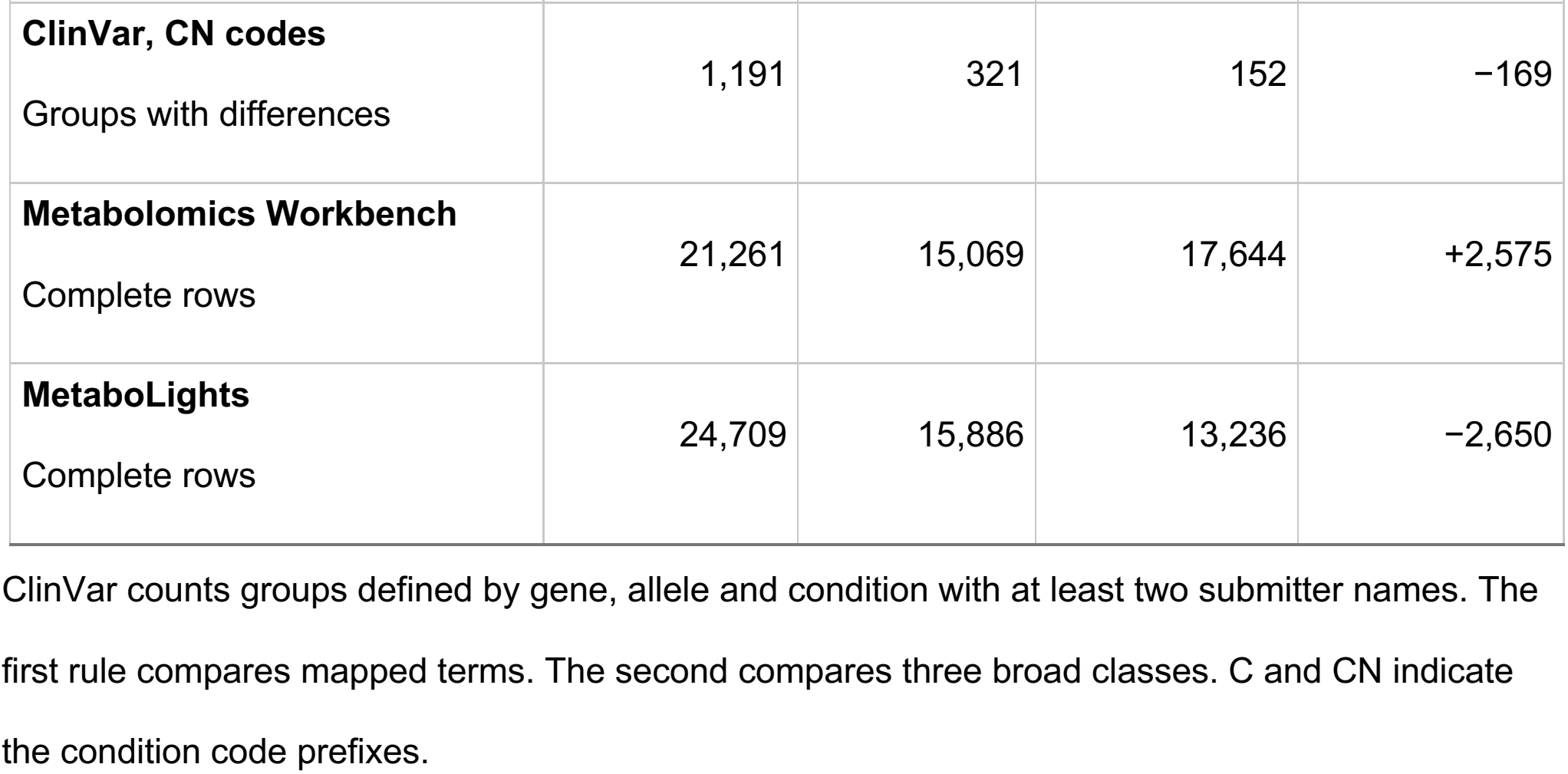
How the choice of curation rule changed the count.

| **Source and outcome** | **Eligible units** | **First rule** | **Second rule** | **Change** |
|---|---|---|---|---|
| **ClinVar, C codes**<br>Groups with differences | 46,500 | 18,090 | 11,793 | −6,297 |
| **ClinVar, CN codes**<br>Groups with differences | 1,191 | 321 | 152 | −169 |
| **Metabolomics Workbench**<br>Complete rows | 21,261 | 15,069 | 17,644 | +2,575 |
| **MetaboLights**<br>Complete rows | 24,709 | 15,886 | 13,236 | −2,650 |

ClinVar counts groups defined by gene, allele and condition with at least two submitter names. The first rule compares mapped terms. The second compares three broad classes. C and CN indicate the condition code prefixes.

Metabolomics counts feature rows with linked columns. The first rule admits numeric zeros when exports do not conflict. The second accepts text zeros paired with JSON nulls in Workbench or withholds numeric zeros in MetaboLights. Change equals the second count minus the first.

The corresponding proportion was 35.5% in 2025 (6,061 of 17,096). Among 42,912 groups present in both releases, the proportions were 35.4% in 2025 and 35.5% in 2026. In 2026 the mean of the 45 gene-specific proportions was 55.3%. Omitting any one gene left the pooled proportion between 33.5% and 41.6%.

The reference sequence matched at all 158,421 distinct alleles. Normalization changed no grouping keys. All 335,464 versioned submissions matched the XML classifications. We recovered all 50,950 submissions in groups with differing terms. Using organization identifiers gave the same counts. Requiring one matching XML condition code left 46,009 groups. Of 17,453 groups with differing terms, 5,938 (34.0%) appeared uniform after grouping.

Restricting the analysis to submissions that contributed to the aggregate left 30,386 groups. Of the 12,642 with differing terms, 3,192 appeared uniform after grouping (25.2%).

Only 633 groups had interpretable inheritance information for every submission. In 516, all submissions specified the same mode. Of these, 142 had differing classifications and 82 of those differences disappeared after grouping. Requiring complete inheritance information would therefore exclude most of the records under study.

### When a zero changes eligibility

Of 47,282 feature rows in 198 tables, 1,312 lacked linked columns. Across 6,808,895 linked positions we distinguished 472,277 numeric zeros from 564,865 blanks and 44,089 export conflicts. In 22 Workbench studies, 32,868 text zeros were paired with JSON nulls. In ST002941, accepting the text zeros made all six rows complete. Withholding the disputed values left none complete.[16] In MetaboLights study MTBLS740, 43 of 58 rows were complete when zeros counted as measurements. Six remained complete when we withheld zeros.[17] The zero rules changed completeness in 21 of 61 eligible Workbench projects and 18 of 56 eligible MetaboLights projects. Across all eligible rows, completeness rose by 12.1 percentage points in Workbench and fell by 10.7 points in MetaboLights. With equal weight per project, the changes were +14.0 and −12.6 points, respectively. Omitting one project at a time gave increases of 7.4 to 14.7 points in Workbench and decreases of 6.9 to 12.2 points in MetaboLights.

Restricting columns to study samples left 60 eligible Workbench projects and 20 eligible MetaboLights projects. Under the alternative rules, 1,244 additional rows qualified in Workbench and 1,161 fewer qualified in MetaboLights.

### What agreement on shared cells misses

Six of the eight additional tables supported a full comparison. None contained numeric zeros or text zeros paired with JSON nulls, so the rules gave identical counts. Workbench study ST002746 had 306 feature rows in text and 101 in JSON. All 4,747 values in the shared rows agreed. Using JSON alone would have omitted 205 rows containing 9,635 populated cells. All 205 had numeric feature labels, and 204 lacked a deposited InChIKey.[18] The MetaboLights assignment file for MTBLS807 listed 30 features without sample abundance columns.[19]

Sample links created a different problem in the main collection. One MTBLS530 assay file repeated a single row 47 times. We kept 7,120 populated entries from the affected table without assigning them to samples. Its companion table supplied 11,703 linked positions.[20]

### When a feature has several possible identities

In ST003673, the label “pregnanolone/allopregnanolone sulfate” left unclear whether “sulfate” applied to both names.[21] Identifiers also required interpretation. Among 158 PUBCHEM fields containing separators, 52 had ambiguous formatting and one had incomplete structure data. Of the 105 remaining fields, 93 mapped to multiple full InChIKeys. In 68 of these, the keys shared the first block, which encodes core molecular structure.[15]

## DISCUSSION

Grouping pathogenic and likely pathogenic classifications may suit a study of classification direction. The same decision erases a change in certainty. A researcher should be able to retrieve a dissenting submission’s wording, date and source after aggregation. In our analysis, 15,988 of 18,411 groups with differences contained neither an expert panel submission nor a practice guideline.

In metabolomics, compare row and column inventories before comparing cell values. The extra rows in ST002746 would be invisible to any test restricted to matched cells. For linked cells, a numeric zero still needs an assay-specific interpretation. Blanks, controls and calibration data help establish what the instrument could measure.[22] Table 2 pairs these and related risks with reporting recommendations.

**Table 2.** What to check and report before reusing public records.

| **Source and risk** | **Check before combining records** | **Report with the analysis** |
|---|---|---|
| **ChEMBL**<br>Assay labels can mix signals. | Read the assay description and verify target, species and measured response. | Assay and target IDs, original and standard values, units, qualifiers and discordant counts. |
| **BindingDB**<br>Potency and affinity can be mixed. | Match constructs, ligand forms and endpoints to the experiment. | Sequence or construct, endpoint, conditions, relation and source citation. |
| **PubChem BioAssay**<br>An active call can lack a potency. | Separate single-dose screens from concentration-response assays. | Assay and substance IDs, readout, cutoff and counts with quantitative results. |
| **IUPHAR/BPS Guide to Pharmacology**<br>Summaries can pool experiments. | Check the action, species and parameter against the cited experiment. | Ligand and target IDs, scale, ranges and links to primary measurements. |
| **Across pharmacology sources**<br>Imports can repeat a result. | Match publication, compound, assay and value. Protect true replicates. | Matching keys, salt policy, duplicate counts and uncertain links. |
| **ClinVar**<br>An aggregate can hide different terms. | Check allele, condition, inheritance and assertion type. Retain dates and review status. | Release, versioned IDs, missing inheritance, submitters and differences within and across classes. |
| **Metabolomics Workbench**<br>Exports can disagree. | Compare file inventories. Align features and samples across exports before recoding. | Project and analysis IDs, unmatched rows, cell conflicts and complete rows under each rule. |
| **MetaboLights**<br>Column order can misassign samples. | Trace each column through assay and sample files. Flag repeated or unmatched links. | File versions, linkage keys, disputed columns and populated values withheld. |
| **Both metabolomics repositories**<br>A name may fit several structures. | Keep the feature, alternative names, identifiers, ion forms and supporting evidence. | Identification level, candidate structures, ambiguous IDs and counts before merging ions. |
| **Both metabolomics repositories**<br>Values and samples may be incomparable. | Check units, processing, controls, zero codes, detection limits and repeated subjects. | Scale, processing order, quality checks, cell counts by state and subject overlap across splits. |

IDs, identifiers. Record the release, original value, decision and reason for every source. Supplementary file S1 expands these recommendations and provides a decision log.

Datasheets describe how datasets were collected and processed.[23] The RECORD statement calls for reporting how routinely collected health records were selected and linked.[24] A dataset contract extends these questions to a particular use. Authors specify a decision they can test and report the difference it makes.

For ST002746, a Methods section could read, “We retained 306 feature rows from the text export. Of these, 101 had corresponding JSON records and 205 were available only in text. We restricted the cross-export comparison to the 101 matched rows.” Each count has a clear denominator and the reader knows which observations remain available.

These comparisons describe the selected deposits. Submitters may share evidence, and repeated releases can include the same submissions. Larger tables and genes with more differing classifications carry more weight in the pooled analyses. Because the median change in completeness was zero in both repositories, we recommend reporting the number of affected projects alongside the pooled result. A structure key describes a candidate in a database. Establishing which compound produced a signal requires analytical evidence.

Supplementary file S1 provides a dataset contract template and worked examples. Supplementary file S2 reports the counts and sensitivity analyses. Supplementary Table S3 identifies the studies in each analysis.

## CONCLUSION

Before reusing a public database, define what one observation represents and what evidence permits combining records. Preserve the original classifications, labels and values. Report what was excluded, why, and how the result changes under a plausible alternative.

## ACKNOWLEDGMENTS

We thank the ClinVar submitters and the investigators who deposited the metabolomics studies. We used the NIH Common Fund National Metabolomics Data Repository at Metabolomics Workbench (https://www.metabolomicsworkbench.org/). Support for these resources includes awards U2C-DK119886, 3OT2OD030544 and 1U2C-DK119889.

We used OpenAI Codex for literature review and manuscript preparation.

## AUTHOR CONTRIBUTIONS

Nael and Elokely conceived the study, developed the methods and validated the results. Nael conducted the investigation and curated the data. Elokely developed the software, performed the analysis and supervised the study. Nael, Alakonda and Elokely drafted, revised and approved the manuscript.

## ETHICS

We used only public data and obtained no institutional review board determination.

## DATA AVAILABILITY

Zenodo hosts the pharmacology data, ontology and code.[3] ClinVar, GRCh38 and PubChem are public.[6, 7, 9, 14] Supplementary Table S3 provides full citations and links for all 131 studies, including 66 from Metabolomics Workbench and 65 from MetaboLights.[10, 11] The analysis code, source manifests and checksums are available at https://github.com/kelokely/biomedical-dataset-contracts/tree/v1.0.0.

