## Supplementary material for "What to curate and report when reusing public biomedical data": SI files

### SUPPLEMENTARY FILE S2 / ANALYSIS COUNTS AND SENSITIVITY CHECKS

#### What to curate and report when reusing public biomedical data

Manal A. Nael, Laxman Alakonda, and Khaled M. Elokely

##### Effect of grouping ClinVar classifications

We compared terms within groups defined by gene, allele and condition across 45 genes. Each eligible group had at least two distinct submitter names. The last column shows the percentage of groups with differing terms that appeared uniform when we combined related terms into three classes.

| Release or selection rule | Eligible | Differing | Concealed | Percent |
| --- | ---: | ---: | ---: | ---: |
| December 2026 | 47,691 | 18,411 | 6,466 | 35.1% |
| December 2025 | 43,151 | 17,096 | 6,061 | 35.5% |
| Shared groups in 2026 | 42,912 | 17,216 | 6,117 | 35.5% |
| Shared groups in 2025 | 42,912 | 16,979 | 6,011 | 35.4% |
| Distinct organizations | 47,691 | 18,411 | 6,466 | 35.1% |
| One matching condition code | 46,009 | 17,453 | 5,938 | 34.0% |
| Contributing submissions only | 30,386 | 12,642 | 3,192 | 25.2% |
| Assertion criteria provided | 43,382 | 15,961 | 5,126 | 32.1% |
| Single nucleotide substitutions | 39,805 | 17,064 | 5,418 | 31.8% |
| Same recorded inheritance mode | 516 | 142 | 82 | 57.7% |

The last six rows test separate selection rules in the 2026 release. All 335,464 versioned submissions matched the source classifications. Omitting one gene at a time left 33.5% to 41.6% of differences concealed. The mean across equally weighted genes was 55.3%.

##### Effect of zero handling on row completeness

A complete row had an admissible number in every linked column. For Metabolomics Workbench, the alternative rule accepted a text zero when the JSON export recorded a null. For MetaboLights, the alternative withheld recorded zeros. All other rules stayed fixed.

| Source and columns | Eligible rows | Complete at baseline | Complete under alternative | Change in rows |
| --- | ---: | ---: | ---: | ---: |
| Workbench, all linked | 21,261 | 15,069 | 17,644 | +2,575 |
| Workbench, samples only | 21,190 | 17,007 | 18,251 | +1,244 |
| MetaboLights, all linked | 24,709 | 15,886 | 13,236 | −2,650 |
| MetaboLights, samples only | 17,495 | 11,559 | 10,398 | −1,161 |

Across all linked columns, completeness changed in 21 of 61 eligible Workbench projects and 18 of 56 eligible MetaboLights projects. With equal weight per project, the mean changes were +14.0 and −12.6 percentage points, respectively. The median change was zero in both repositories.

##### Checks in eight additional studies

Six tables supported a complete comparison and gave identical counts under both rules. MTBLS807 supplied no abundance columns. In ST002746, all 4,747 shared values agreed, but the text export contained 205 additional rows with 9,635 populated cells. All 205 rows had numeric feature labels and 204 lacked a deposited InChIKey.

#### PubChem compound identifiers

On 16 December 2026, PubChem returned InChIKeys for 153 of the 155 identifiers. Records 348277337 and 348277338 lacked keys. The identifiers describe candidate structures.

| | | | | |
| --- | --- | --- | --- | --- |
| 204 | 441 | 496 | 515 | 587 |
| 614 | 743 | 752 | 790 | 875 |
| 1131 | 1424 | 1662 | 2108 | 2174 |
| 2764 | 5780 | 5997 | 6251 | 6675 |
| 6912 | 7405 | 8181 | 8216 | 8988 |
| 10690 | 18950 | 24417 | 65041 | 65254 |
| 69417 | 82308 | 83697 | 83944 | 84265 |
| 88180 | 92135 | 92779 | 92836 | 94154 |
| 94159 | 94180 | 94318 | 94715 | 98504 |
| 122045 | 123689 | 123701 | 123831 | 128869 |
| 145742 | 151152 | 151261 | 168408 | 169148 |
| 185698 | 222528 | 439174 | 439194 | 439286 |
| 439459 | 439680 | 439685 | 439713 | 439714 |
| 439885 | 439887 | 439917 | 439960 | 440355 |
| 440864 | 440877 | 441478 | 444212 | 444305 |
| 444791 | 445238 | 445639 | 637517 | 643757 |
| 643798 | 700653 | 759256 | 3036743 | 3085666 |
| 3382778 | 4011971 | 4022661 | 4277439 | 4418048 |
| 5244176 | 5280498 | 5280933 | 5280934 | 5281116 |
| 5281127 | 5282281 | 5282761 | 5282768 | 5282769 |
| 5282844 | 5282944 | 5282945 | 5282947 | 5289590 |
| 5312830 | 5312860 | 5459993 | 5460407 | 5497181 |
| 6426709 | 6432564 | 6441392 | 6602431 | 6993089 |
| 6993090 | 6994972 | 6995013 | 7058174 | 7064571 |
| 7408076 | 9548602 | 11025495 | 11065598 | 11286529 |
| 11622593 | 11862129 | 11902928 | 11953814 | 11954205 |
| 12310779 | 12575964 | 13847309 | 14284565 | 16019980 |
| 17903417 | 20057357 | 21116917 | 21124703 | 21125002 |
| 23677976 | 42607495 | 46783527 | 53477789 | 53480656 |
| 53480667 | 54110629 | 71581135 | 90658453 | 92013662 |
| 121596216 | 129670631 | 135398638 | 348277337 | 348277338 |

#### Source manifests and analysis files

The versioned repository contains the analysis scripts and checksums. The links below open the files used in this comparison. Supplementary Table S3 gives the individual study citations.

| Source | Files in version 1.0.0 | Contents |
| --- | --- | --- |
| ClinVar and GRCh38 | Source checksums | Two ClinVar releases and the reference assembly |
| Metabolomics | Main manifest | 636 source files from 123 studies |
| Additional studies | Additional manifest | 32 source files from eight studies |
| PubChem | Compound records | 155 identifiers and returned InChIKeys |
| Sensitivity analyses | Results by unit | Changes by gene, study and project |
