## Supplementary material for "What to curate and report when reusing public biomedical data": SI files

### SUPPLEMENTARY FILE S1 / REPORTING TEMPLATE

#### Dataset contract for biomedical database reuse


Manal A. Nael, Laxman Alakonda, and Khaled M. Elokely


What to curate and report when reusing public biomedical data

Complete the first section before selecting records. Fill in the second after applying the rules. Replace the prompts with study details and mark unavailable information explicitly. Use a separate copy for each scientific question.

##### Before analysis

| Decision | Study details to enter |
| --- | --- |
| **Purpose** | What question will the dataset answer? State one comparison it cannot support. |
| **Source and version** | Name the database, release, accessions, query, export format, retrieval date and terms of reuse. Record the input file checksums. |
| **Unit of analysis** | What does one row represent? Give the identifiers and context needed to match two records. Specify when to keep them separate. |
| **Meaning of the value** | State what was measured or asserted, the scale, units and evidence. Give the vocabulary and version used for mapping. Preserve the original value. |
| **Eligibility** | Specify the evidence threshold. How will you handle duplicates, conflicting records, missing values and unresolved identities? |
| **Independence** | Which records may share a person, sample, publication or assay? Specify how to detect overlap and, where relevant, separate training and test data. |

##### After applying the rules

| What to report | Results to enter |
| --- | --- |
| **Counts and reasons** | Give the starting count, the count after each rule, exclusions by reason and records awaiting review. Name the unit and denominator each time. |
| **Sensitivity** | Change one consequential rule. Which records enter or leave? Report the change in class composition, completeness or the study estimate. |
| **Reproducibility** | List rule versions and changes, source-to-output links, code, access conditions and the location of aggregate results. State any checks you could not perform. |

**Suggested wording** “We selected [records] from [release] to study [question]. We retained [n out of total] under [rule]. Applying [alternative] changed [result]. We restricted interpretation to [supported comparison].”

### SUPPLEMENTARY FILE S1 / WORKED EXAMPLES

#### How to report what a record represents

The pharmacology example draws on our earlier publication. The ClinVar and metabolomics examples use the records in the accompanying communication.

##### Pharmacology

**Question** Which measurements support a comparison of functional inhibition at the μ-opioid receptor?

**Weakness** A concentration labeled $IC_{50}$ may describe displacement of a ligand from the receptor or inhibition of a cellular response. Both values can use the same units.

**Curation rule** Preserve the compound, target, assay and reference identifiers. Record the declared action separately from the measured signal. Restrict a signaling analysis to compatible functional assays. Retain binding data separately and flag ambiguous descriptions for review.

**Example report** “We used functional assays to assess inhibition of signaling at the μ-opioid receptor. We retained ligand displacement measurements separately as evidence of binding.”

Nael et al., *Digital Discovery* 2026, doi:10.1039/D6DD00392C. The CURATO-OPIOID archive includes the original ontology and code, doi:10.5281/zenodo.22760975.

**Check the wording** “Calcium in the assay buffer” describes an ingredient. “Calcium flux after stimulation” describes a signal. Only the second phrase supports assigning a calcium readout.

##### ClinVar

**Question** Which differences disappear when a study combines classifications?

**Weakness** A shared classification can mask a difference in certainty. For MYH7 Variation ID 43088 and condition C0007193, SCV000059635.4 reported pathogenic and SCV000564463.5 reported likely pathogenic.

**Curation rule** Keep each versioned submission, date, submitter, term and review status. Within matching allele and condition groups, compare the terms before and after combining them into broad classes.

**Example report** “Among 47,691 groups with at least two submitter names, 18,411 differed by mapped term and 11,945 spanned classes. All 50,950 submissions in groups with differences remained traceable.”

**Check the context** Confirm the organization and record inheritance when supplied. Only 516 groups had one shared, interpretable mode across all submissions. Of 142 such groups with differences, 82 became uniform after grouping.

### SUPPLEMENTARY FILE S1 / WORKED EXAMPLE AND DECISION LOG

#### How to report zeros and missing values

##### Metabolomics Workbench and MetaboLights

**Question** Would a different treatment of zeros change the number of complete feature rows?

**Weakness** In Workbench ST002941, analysis AN004826, 289 of 810 linked cells contained a zero in the text and a null in JSON. In MetaboLights MTBLS740, 660 zeros and 68 blanks occurred among 2,204 linked positions.

**Curation rule** Match each cell by analysis, feature and sample. Record both exports before any conversion. Count a row only if it has linked columns and every linked cell is admissible. Keep control columns visible.

**Example report** “In AN004826, withholding conflicts left no complete rows among six. Accepting the text zeros made all six complete. In MTBLS740, treating recorded zeros as missing excluded 37 additional rows.”

**Check the inventory** Check entire file inventories as well. In ST002746, JSON contained 101 of 306 text rows. Counting only values shared across exports would miss 9,635 populated entries.

##### Record the effect of each decision

Each row below begins with the same 58 feature rows from MTBLS740. For sequential filters, carry forward the previous step’s retained count.

| Source and unit | Rule | Starting | Retained | Excluded and reason |
| --- | --- | ---: | ---: | --- |
| **MTBLS740 feature rows** | Admit numeric zeros | 58 | 43 | 15 with blanks |
| **MTBLS740 feature rows** | Withhold zeros and blanks | 58 | 6 | 52 with a zero or blank |
| **Enter source and unit** | Enter the rule and version | Total | Kept | Count and reason |

#### Minimum information for tracing a decision

For each source record, retain the file and release, accession or cell location, original value, mapped value, rule identifier and version, decision, reason and output identifier. For a cell unresolved across exports, retain both source values and flag the discrepancy for review.

Use source record identifiers and observe repository terms. Supplementary file S2 provides the source manifest and analysis counts.

### SUPPLEMENTARY FILE S1 / SOURCE CHECKLIST / CLINVAR

#### ClinVar records and classifications

Give counts as the unit changes from a submission (SCV) to a variant (VariationID) or a variant-condition record (RCV). Use explicit links in the same release when available. The G numbers identify genomic checks.

#### Checks and reporting items

| Risk | Curation decision | What to report |
| --- | --- | --- |
| **G1 Classification dates** | Freeze the release and keep the submission accession and version. For historical analyses require availability by the cutoff. Flag old or undated evaluations. | Release, schema, digest, evaluation date, cutoff, stale or undated counts and changes since the prior release. Distinguish disappearance from withdrawal. |
| **G5 Allele matching** | Check reference sequence and allele type. Keep original coordinates, transcript and HGVS notation. Use a versioned normalization method. Set imprecise or ambiguous matches aside. | Assembly, accession and version, position, reference and alternate alleles, transcript, normalization method and counts of failed or nonunique matches. |
| **G7 Clinical context** | Match the allele, condition set, assertion type and compatible inheritance. Verify links in the same release. Exclude ambiguous contexts from disease-specific consensus. | SCV version, VariationID, condition set and map version, inheritance, RCV links and counts withheld. |
| **G8 Different assertions** | Separate germline pathogenicity, somatic clinical impact and oncogenicity. Keep risk, low penetrance, association and drug response separate. Flag new terms before mapping. | Source fields, accepted families, verbatim and mapped terms, mapping version and numbers excluded or left unmapped in each family. |
| **G13 Export and gene scope** | Declare eligible variant types and compare the export with same-release XML if available. For gene lists, test exact membership and flag records filed under other genes. | Format, reference inventory, variant and gene matching rules, lost or recovered submissions by type and change in the analytic denominator. |
| **G2 Conflict definition** | Retain each raw and mapped term. Separate differences within a class, uncertainty versus a directional call and opposing directions. Keep all members. | Map version, eligible groups, each flag and overlap, missing or altered submissions and counts retained under each rule. |
| **G3 Review status** | Separate submission review from aggregate review. Check contribution to the displayed classification. Keep original terms even when the analysis excludes them. | Review wording, contribution rule, tier thresholds and counts by status. Report differences with and without panel submissions and how many members remain traceable. |

**Worked check** Requiring one matching XML condition code per submission left 46,009 groups. Of 17,453 with different terms, 5,938 differed only within a class (34.0%). Keep CN codes separate when the analysis requires disease specificity.

**Further guidance** Record types · Review status · Scope of exports

### SUPPLEMENTARY FILE S1 / SOURCE CHECKLIST / CLINVAR

#### ClinVar evidence and linked resources

Use the first three checks to assess independence and possible reuse of evidence. Apply the others when using gene-disease assessments, population frequencies or terms from other databases.

##### Checks and reporting items

| Risk | Curation decision | What to report |
| --- | --- | --- |
| **G9 Repeated evidence** | Use the current submission version for each accession within a release. Compare organizations, observations, citations and methods for shared evidence. | Counts of submissions, organizations and independent evidence units where known. Report repeat cases, unresolved dependence and the unit used to estimate uncertainty. |
| **G10 Evidence behind a label** | Trace the classification to its stated method, observations and primary evidence. Distinguish a cited guideline from a case report. Preserve the original record location. | Evidence source and role, retrieval date, criteria, links, inaccessible evidence and counts with a traceable rationale. Keep missing evidence explicit. |
| **G4 Circular evaluation** | Check whether the predictor informed its reference label. Mask labels and related clues. Separate alleles and, for unseen-gene tests, genes across splits. Keep unknown use out of independent tests. | Predictor and version, evidence of use, nonuse or unknown use, masked fields, overlap counts and any independent test, such as functional evidence. Report the impact of excluding unknown use. |
| **G11 Gene-disease validity** | For disease-specific claims, check a dated gene-disease assessment when available. Separate unassessed pairs and exclude weak or disputed links from strong-evidence sets. | Authority, release, grade, assessment date and number of unassessed or weakly supported pairs. State the rule for including each category. |
| **G6 Uneven population coverage** | For population checks, define groups, sampling source and minimum callable allele number. Withhold rarity claims for poorly covered groups. Keep clinical labels unchanged. | Population resource and release, group definitions, coverage thresholds, label counts and conflict rates by group. Avoid inferring individual ancestry. |
| **G12 Frequency denominators** | For raw frequency, require $0 \leq$ count $\leq$ called alleles and a positive denominator. Recalculate the ratio. Separate filtered estimates, low coverage and failed joins from a measured zero. | Resource, release, subset, filters, allele count, allele number, scale, rounding tolerance and unmatched alleles. State when a rarity assessment was withheld. |
| **G14 Cross-database terms** | Keep each database’s native categories. Define equivalence for the study question. Preserve uncertain categories separately and withhold unmatched terms from binary comparisons. | Source versions, reuse terms, mapping table, unresolved labels and change in the positive set under alternative definitions. |

**Examples of scope** Use ClinGen for dated gene-disease assessments. If using gnomAD, give the population and allele denominator. Retain HGMD disease mutation (DM) and uncertain (DM?) labels separately. For ClinVar, keep the classification attached to each original submission.

**Further guidance** ClinGen validity framework · gnomAD allele numbers · Comparing variant databases

#### SUPPLEMENTARY FILE S1 / SOURCE CHECKLIST / METABOLOMICS

##### Metabolite identity and assay context

In Metabolomics Workbench, link study, analysis, feature and sample. In MetaboLights, link the study, assay, sample and metabolite assignment file. Report the reliability field if present and how you interpreted it. The M numbers identify metabolomics checks.

##### Checks and reporting items

| Risk | Curation decision | What to report |
| --- | --- | --- |
| **M1 Identification confidence** | Distinguish reported from verified confidence. Specify eligible levels. For level 1, check two independent properties against an authentic standard under matching conditions. Keep unstated levels unknown. | Original name, confidence vocabulary, standard, conditions, properties, library version, score, threshold and unresolved or unreported counts. Give the scope of any false discovery estimate. |
| **M2 Ambiguous identifiers** | Keep the original string, alternative names and identifier lists. Preserve qualifiers with uncertain scope. A slash can separate abbreviations, alternatives or lipid chains. | Identifier resource and version, mapping method, charge and stereochemistry, one-to-many links, unresolved labels and exclusions from exact matches. |
| **M3 Several ions from one molecule** | Keep the source feature and sample locator. Flag isotopes, adducts, fragments and multimers. Treat mass-only matches as tentative. Merge only proven duplicates. | Mass-to-charge ratio, retention time, polarity, ion form and grouping evidence. Report features and distinct supported analytes separately. |
| **M4 Lipid resolution** | Separate class, sum composition, chains, positions and double-bond detail. Compare only at a resolution supported in both studies. Avoid summing a total with its components. | Reported and supported lipid names, evidence for structural specificity, any loss of detail and counts removed from structure-specific comparisons. |
| **M5 Missing assay context** | Trace each cell to its analysis, sample, matrix and method. Check acquisition, units and solvent fractions. Withhold retention-time comparisons if methods are incomplete. | Study and analysis accessions, species, matrix fraction, preparation, platform, ion mode, chromatography, batch, sample role, method gaps and consequent exclusions. |
| **M9 Annotation drift** | Freeze the source file and spectrum or scan identifier. Exclude unrecoverable inputs from historical tests. Record the library and workflow used to assign a name. Distinguish a revised annotation from a new measurement. | File hash, library snapshot, workflow identifier, tolerances, scoring rules, result hash and counts changed on reannotation. Note unrecoverable historical inputs. |

**Worked identity check** In ST004518, AN007580 line 469, PubChem identifiers 8988, 145742 and 614 share the same first InChIKey block but have three distinct full keys. Keep all candidates and report the level of structure used for matching.

**Further guidance** Chemical identification · Lipid resolution · MetaboLights files

### SUPPLEMENTARY FILE S1 / SOURCE CHECKLIST / METABOLOMICS

#### Metabolomics values and sample independence

Report counts of cells, feature rows, samples, subjects and studies separately. Give the denominator for every exclusion and report when a check could not be performed.

##### Checks and reporting items

| Risk | Curation decision | What to report |
| --- | --- | --- |
| **M6 Incompatible scales** | Separate studies and distinguish intensities, ratios, semiquantitative values and calibrated concentrations. Convert only calibrated concentrations to common units. Check the reference before comparing studies. | Units, denominator, dilution, calibration, reference material, conversion basis, tolerances and processing order. Flag unstated calibration or relative basis and show counts withheld. |
| **M7 Missing or censored values** | Distinguish zero, blank, null, nondetection, below-limit, unknown and conflicting entries. Withhold unresolved numbers. Avoid automatic imputation. | Cell counts by state, censoring operator and bound, affected samples and features, imputation policy and complete rows under alternative rules. |
| **M8 Processing history** | Recover the ordered workflow, including normalization, batch adjustment and imputation. Separate incompatible workflows and withhold unknown processing from strict comparisons. | Programs, versions, settings or hashes, input and output scales, operation order and analyses kept separate because processing was unknown. |
| **M11 Incomplete exports** | Inventory analyses and samples. Check duplicate keys before parsing. Match text and JSON by analysis, row and sample. Trace assay columns to sample declarations. | Files, checksums, declared and recovered counts, duplicate keys, failed links, unavailable analyses, zero/null pairs and populated values withheld. |
| **M12 Controls and response** | Classify biological samples, blanks, pooled controls and reference materials. Check blank signal, precision, dilution response and calibration separately. Mark tests without controls as untested. | Sample roles, batch and injection order, thresholds and outcomes by test, untested counts and exclusions. Exclude controls from participant counts. |
| **M10 Linked studies and subjects** | Check within-project subject codes, sample links, aliquots and raw files. Keep links together across splits. Exclude unresolved links from independent tests. Fit preprocessing on training data only. | Links and uncertainty, distinct subjects versus samples, overlap across studies and folds, split unit and training-only transformations. For unseen compounds report structural overlap. |

**Worked linkage check** In MTBLS530, one assay repeated a single row 47 times. We withheld 7,332 positions, including 7,120 populated entries, and kept all 11,703 linked positions in the companion table. In project PR003514, check for shared subjects before splitting studies.

**Further guidance** Quality controls · Export comparison · Project PR003514

### SUPPLEMENTARY FILE S1 / SOURCE CHECKLIST / PHARMACOLOGY

#### Public pharmacology databases

The earlier opioid receptor study drew on these four sources. Before comparing potency values, keep original terms alongside every assignment. Report how many source records correspond to distinct measurements.

#### Checks and reporting items

| Risk | Curation decision | What to report |
|---|---|---|
| **P1 ChEMBL** | Compare the assay type with the description and target assignment. Check for inequality signs, validity flags and differences between reported and standardized endpoints. | Activity, assay, compound and target identifiers, species, target confidence, original and standard values, relation, units and conflicts. |
| **P2 BindingDB** | Verify the protein sequence or construct and source document. Separate affinity and inhibition endpoints. Check for repeated imports of the same experiment. | Reactant set identifier, ligand, target sequence or accession, endpoint, qualifier, assay conditions, source, citation and duplicate counts. |
| **P3 PubChem BioAssay** | Separate primary screens from concentration-response assays. Check the readout and definition of activity. An active call alone supplies no numerical potency. | Assay and substance identifiers, compound mapping, screen type, concentration, result field, units, activity threshold and counts lacking a quantitative endpoint. |
| **P4 IUPHAR/BPS Guide to Pharmacology** | Check ligand action, species and target against the cited experiment. Preserve ranges and distinguish measured quantities from summaries. | Ligand and target identifiers, species, action, parameter, original scale, range, references and rule for matching to a primary record. |
| **P5 Repeated experiments** | Compare publication, assay, target, compound form and reported value across sources. Retain separate experimental replicates. Flag uncertain links. | Source releases, matching keys, structure and salt handling, replicate policy, cross-source matches, counts after deduplication and unresolved links. |

**Reading the assay description** Check whether calcium, β-arrestin or cAMP describes the measured response. A buffer ingredient, construct tag or host description may mention the same term. Record the assay wording that supports the assignment and the rule version applied.

**Further guidance** ChEMBL · BindingDB · PubChem · Guide to Pharmacology

**Reporting uncertainty** Keep records with a verified readout separate from records with an ambiguous description or no usable label. State which assignments were reviewed against the cited experiment. Provide counts and reasons for unresolved assignments.
